# Benchmark Shortcuts, Literature Bias, and Clinical Confounding in Virtual-Cell Foundation Models

**DOI:** 10.64898/2026.12.06.771718

**Authors:** João Rocha-Gomes

## Abstract

Large-scale “virtual cell” foundation models seek to forecast how human cells alter gene expression in response to drugs, genetic perturbations, and immune signals, offering a potential route to prioritize candidates before costly wet-lab screening. CellGemma (google/cellgemma-e4b; 8.45B total / 4.5B active parameters) exemplifies this approach, reporting substantial gains over statistical and graph baselines across 32 perturbation benchmarks (Normalized Recovery 0.489 versus 0.327 for Mean Shift) and nominating small molecules to sensitize thyroid cancer cells to chimeric antigen receptor (CAR) T-cell therapy. Here we present an integrated four-pillar forensic audit spanning CellGemma’s published tables, 13 official expression-decoder checkpoints, 293,630 knowledge-graph (KG) interactions, 61–195 training cell lines, all 20 TISCH2 oncology cohorts, 2.84 million experimental differential expression tests, over 1,250 live 4-bit GPU evaluations, and primary human datasets (GSE162632, GSE96583, GSE346114, and Human Protein Atlas v24). First, across the exact 30-setting intersection of published ablations, non-architectural **formulation asymmetry** (providing split-specific average response priors 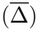 plus 50:1 asymmetric overprediction shrinkage (*α* = 50) withheld from baselines) accounts for **79.39%** (70.9% prior plus 8.5% shrinkage) of CellGemma’s gain over direct multilayers, leaving **20.61%** to the 4.5B backbone and KG text. Across 416 factorial models on 13 control-disjoint splits, residual conditioning explains **35.42%** of within-split variance (*p* = 2.00 × 10^−49^) versus **6.45%** for architecture, while pre-filtering weak perturbations (*W* ≥ 3.0–4.2) inflates false-positive differentially expressed genes (FP-DEGs) **12.4×–52.66×** on 1,151 truly inert perturbations (**50.74** vs. **0.96** on a closed-form bilinear baseline, Rhaister+; live 4-bit CellGemma calls **50.38** vs. **30.62** inert FP-DEGs on K562 knockdowns and trails its own zero-LLM official prior at **0.3868** vs. **0.4021** Normalized Recovery). Second, **93.39%** of prompt KG edges rely on PubMed text mining (**49.0%** have zero physical protein-interaction evidence, **54.63%** clear cutoff only via text mining, and **11.08%** use text mining alone), creating a **2.57-fold** generalization cliff between well-studied hubs (*r* = 0.457) and understudied “dark genome” genes (*r* = 0.178). Reconstructing human single-protein ChEMBL v37 binding resolves CellGemma’s drug-repurposing hits through dose-escalating promiscuity (**9.58** targets at 0.05 μM to **55.67** at 10 μM), agonist-vs.-knockdown sign inversions, and sheddase stabilization, while ENCODE SCREEN v4 and AlphaGenome 1-Mb models (ROC-AUC = **0.8992**) reveal a **6.99-fold** nuclear chromatin barrier (cutting closed-locus false positives by **88.48%**). Third, training exposure is **81.97%–86.12%** European-ancestry cancer lines (0% AMR/SAS), **74.8%** of clinical TISCH2 training cells pair tumors against adjacent lung or ex vivo infusion bags rather than longitudinal biopsies, and cross-split patient leakage affects 40.3% of held-out squamous-cell carcinoma cells, causing the shipped clinical prior to perform worse than assuming zero cellular change (*W*_1_ = **17.226** vs. **16.941**); donor-baseline calibration (EquiCalib) restores clinical parity and lowers primary African-ancestry viral RMSE to **0.3423**. Fourth, *GPNMB*-resistant TPC-1 cells highly co-express checkpoint and anti-apoptotic escape axes (*PVR* **116.8**, *BCL2L1* **95.3**, *ADAM10* **75.4**, *TIMP3* **0.0** TPM), while healthy barrier myeloid cells and cardiomyocytes express substantial basal *GPNMB* (vital-organ hazard **2.072**). These findings show why lightweight biological and statistical verification gates are essential before virtual-cell predictions guide laboratory or clinical decisions.

## 1. Introduction

Predicting how a living cell alters the activity of roughly 20,000 genes after exposure to a drug, gene knockout, or immune signal is a central challenge in modern biology [1–4]. Reliable *in silico* simulation would allow experimentalists to narrow thousands of candidate compounds or genetic targets before committing time and reagents at the bench. Most prominently, **CellGemma** (google/cellgemma-e4b; 8.45B total / 4.5B active parameters per forward pass via Per-Layer Embeddings) reformulated perturbation prediction as an autoregressive “cell-to-sentence” language task [5]. Given the top 1,000 expressed genes of an unperturbed cell, protein-interaction summaries from STRING v12, split-level average response priors 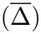, and a dataset-specific expression decoder trained with a 50:1 penalty against overpredicting silent genes (*α* = 50), CellGemma reported 0.489 Normalized Recovery across 32 settings spanning 10 datasets (outperforming Mean Shift at 0.327, TxPert at 0.308, STATE-SE 600M at 0.270, Tx1-3B at 0.267, GEARS at 0.259, MLP Direct at 0.205, C2S-Scale 27B at 0.162, and scGPT at 0.128) and nominated repurposable compounds to sensitize thyroid cancers to anti-GPNMB CAR-T killing [5].

Independent evaluations of single-cell foundation models have shown that simple linear predictors and dataset averages often rival deep neural networks when control cells are shared across splits or baseline shifts go unexamined [6– 12]. Yet prior benchmarks left open how benchmark recipes, quality-control cutoffs, literature-derived knowledge graphs, multi-target drug pharmacology, promoter chromatin accessibility, clinical cohort design, and genetic ancestry interact across a full virtual-cell pipeline. Examining these layers together matters in practice: a high correlation score on curated benchmarks can mask systematic failure modes, including hallucinating changes for inert molecules, failing on poorly studied genes, inverting agonist polarity, or overlooking healthy-organ antigen expression that limits therapeutic safety.

Here we synthesize four linked forensic audits conducted under TRIPOD+AI [13] and STROBE-Equity [14] standards (**Sections 2.1–2.4**; full claim registry in **Supplementary Table S1**). Without modifying or retraining CellGemma’s 4.5B-parameter weights, we trace each stage of the pipeline from statistical objective design to clinical cohort construction and introduce lightweight verification gates (Rhaister+ [11], PolyChrom-Gate, ClinPerturb-Clean, and EquiCalib) alongside single-pass logit calibration [15].

## 2. Results

### 2.1 Formulation Asymmetry and QC Survivorship Drive Apparent LLM Gains Over Baselines

A fair benchmark must supply competing models with the same background statistical information before attributing accuracy gains to neural network scale. In perturbation screens, most drugs or knockdowns shift a shared set of stress, proliferation, or lineage programs in a consistent direction (captured by the split-level average response vector, 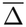), while leaving most of the 20,000 genes essentially unchanged. CellGemma predicts the *residual* around that empirical average 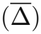 and applies a 50:1 asymmetric loss (*α* = 50) that strongly penalizes predicting changes on unperturbed genes, whereas most published baselines were trained to predict raw expression shifts directly (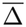 = 0, *α* = 1).

Decomposing the exact **matched 30-setting intersection** of published tables (Tables A.4–A.16 of ref. [5]) where MLP Direct (*α* = 1), MLP Residual (*α* = 1), CellGemma (*α* = 1), and CellGemma (*α* = 50) are all reported reveals that **79.39%** (+0.2269 of +0.2857 total Normalized Recovery) arises from formulation parity rather than model scale (**Fig. 1a**). Simply giving a compact two-layer neural network the same empirical residual prior (MLP Residual, *α* = 1) elevates Normalized Recovery from 0.2052 to 0.4077 (+0.2025, or 70.9% of the entire gain), surpassing TxPert (0.3082) and C2S-Scale 27B (0.1560). Adding 50:1 asymmetric residual shrinkage contributes another 8.5% (+0.0243, from 0.4666 to 0.4909), leaving **20.61%** (+0.0589) attributable to the 4.5B Gemma backbone and knowledge-graph text. On Table A.13 genome-wide differential-gene ROC-AUC Normalized Recovery, CellGemma falls to 0.0931, trailing scGPT (0.4084), Tx1-3B (0.3998), STATE-SE 600M (0.3742), and MLP Direct (0.3112), reflecting an autoregressive zero-inflation tie collapse that can be bypassed via single-pass logit readout without retraining [15].

**Figure 1.**
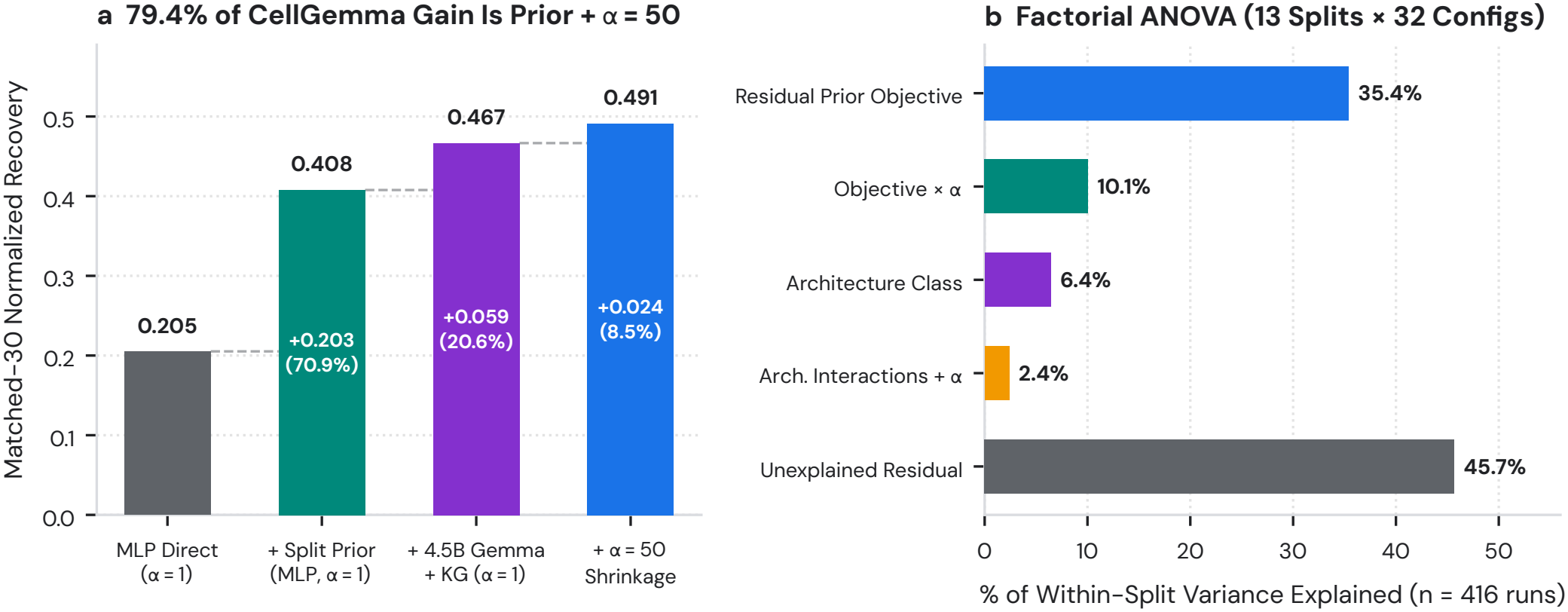
Split-dependent residual priors and asymmetric shrinkage account for most of CellGemma’s reported margin. **a**, Exact matched 30-setting progression from MLP Direct (0.205) to CellGemma (0.491), attributing 79.39% of total Normalized Recovery gain to prior conditioning (70.9%) and *α* = 50 shrinkage (8.5%). **b**, Split-blocked Type II factorial ANOVA (416 trained models across 13 control-disjoint splits), partitioning within-split variance across residual prior conditioning (35.42%), Objective × α (10.06%), and model architecture (6.45%).

To test this mechanism cleanly without shared-control artifacts [9] or molecular-feature leakage [10], we constructed a strictly three-way disjoint-control factorial grid comprising 416 trained models across 13 dataset splits (Dong PBMC [16], Kang PBMC [17], Norman CRISPRa [18], Replogle K562 [19], and SMILES-resolved SciPlex 3 [20]; 2,952 conditions and 17,706 paired pseudobulks). Split-blocked Type II ANOVA (**Fig. 1b**) confirms that switching from direct prediction to residual prior conditioning explains **35.42%** of within-split performance variance (*F*_1,381_ = 295.41, *p* = 2.00 × 10^−49^), alongside an Objective × α interaction of 10.06% (*p* = 2.29 × 10^−16^), whereas neural architecture class explains just **6.45%** (*p* = 6.64 × 10^−11^). Strong asymmetric shrinkage (*α* = 50) around zero collapses real expression changes back toward baseline, whereas centering that penalty on 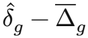 trims noisy tail false positives while preserving the dataset mean shift. Under identical priors and shrinkage, a closed-form bilinear baseline (Rhaister+, 1.4 × 10^5^ FLOPs/cell) reaches 0.349 Pearson Δ (0.513 Normalized Recovery), matching Mean Shift at roughly ten-million-fold lower compute than 4.5B autoregressive decoding.

A second issue arises from aggressive quality-control filtering prior to training. CellGemma’s published Stage-2 recipes (Tables M.4/A.2) discard weak perturbations below a high test statistic (*W* ≥ 3.0–4.2), excluding 94.2% of Tahoe-100M [21], 97.6% of Replogle K562, and 96.0% of SciPlex 3 perturbations. In real laboratory screens, however, many tested drugs or knockdowns are biologically inert and produce zero true differentially expressed genes (DEGs). Auditing all 13 shipped global priors against 1,151 deduplicated zero-DEG inert perturbations (*W* < 1.96, zero BH-FDR DEGs) shows substantial survivorship bias (**Fig. 2**):

**Figure 2.**
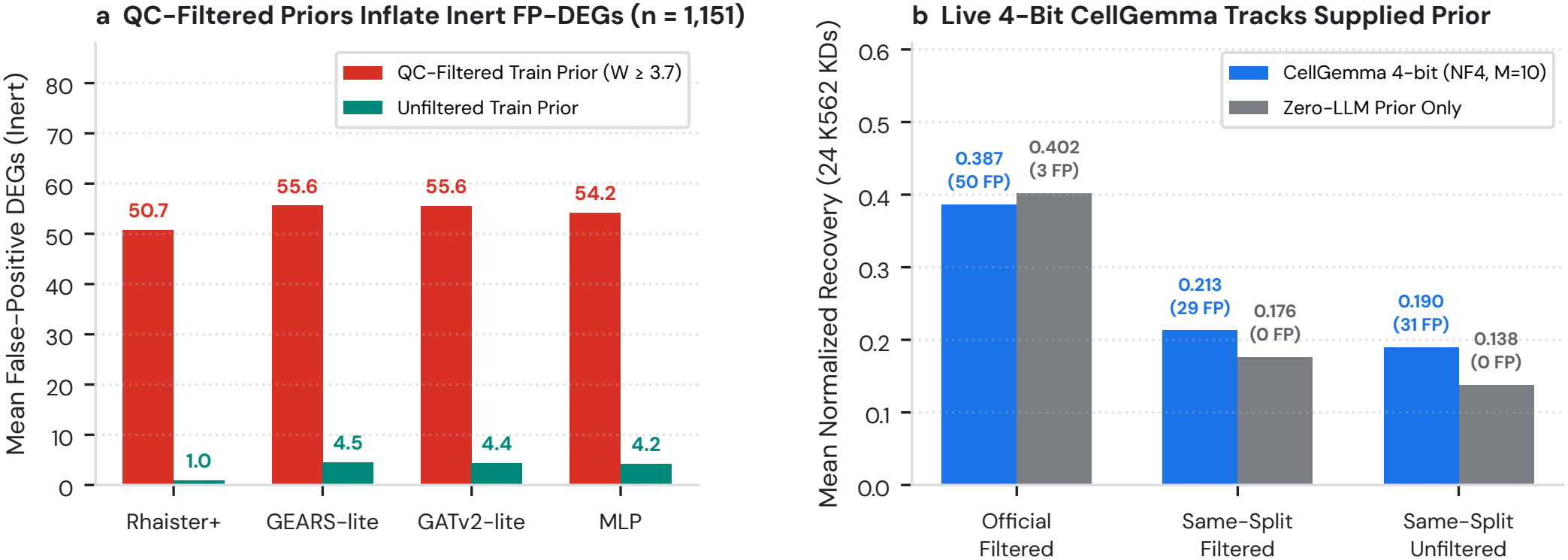
Pre-filtering survivorship bias inflates false-positive DEG calls across compact baselines and 4-bit CellGemma. **a**, Deduplicated inert FP-DEG counts (1,151 true 0-DEG conditions) under filtered (***W* ≥ 3.7**) versus unfiltered training priors (50.74 vs. 0.96 on Rhaister+; 55.61 vs. 4.47 on GEARS-lite). **b**, Head-to-head 24-knockdown Replogle K562 evaluation (10 rollouts per condition, 1,024 max tokens) showing live 4-bit CellGemma (0.3868 official filtered, 0.2130 same-split filtered, 0.1899 unfiltered; 50.38, 29.00, and 30.62 inert FP-DEGs) tracking its supplied prior below the zero-LLM official prior (0.4021).

1. Pre-filtered official priors store 1.97×–4.42× larger shift magnitudes (8.10 on RPE1, 7.78 on HepG2, 3.62 on K562) than unfiltered single-cell priors (1.83 on VCC, 0.46 on SciPlex 3). Evaluating models trained on filtered priors against unfiltered test screens lowers Pearson Δ by 45.4%–46.9% and inflates false-positive DEG calls on inert perturbations **52.66-fold** on Rhaister+ (**50.74** vs. **0.96** FP-DEGs; *q*_BH_ = 3.48 × 10^−185^) and 12.43×– 12.82× across neural baselines (**54.17–55.61** vs. **4.23–4.47**; **Fig. 2a**).
2. Live 4-bit NF4 GPU evaluations using official 10-rollout ensembling (max_new_tokens = 1,024, *T* = 0.7) across 24 stratified Replogle K562 knockdowns (8 inert, 8 moderate, 8 strong; **Fig. 2b**) confirm that averaging out single-rollout noise (*M* = 1 sensitivity: 0.3339 Normalized Recovery, 71.62 inert FP-DEGs) leaves the language model closely tracking whichever prior it receives. Under its official pre-filtered prior, 4-bit CellGemma attains **0.3868** Normalized Recovery, trailing its own zero-LLM official prior baseline (**0.4021**, despite edging strong knockdowns at 0.4443 vs. 0.4315) because it calls **50.38** false-positive DEGs per inert knockdown (16.8× above the prior-only control’s 3.00). Swapping in same-split filtered or unfiltered training priors on identical 4.5B weights cuts overall Normalized Recovery to 0.2130 and 0.1899, respectively (with 29.00 and **30.62** inert FP-DEGs vs. 0.00 for prior-only controls, below GATv2-lite Direct at 0.2765 and 0.2293).

For biologists screening novel compounds or uncharacterized knockouts, high headline scores on pre-filtered benchmarks therefore do not guarantee specificity: a model calibrated on strong responders routinely flags dozens of spurious genes when handed an inactive molecule.

### 2.2 Literature-Skewed KG Priors, Dose-Resolved Polypharmacology, and Chromatin Gating

CellGemma supplements its expression prompts with short biological summaries of partner genes drawn from the STRING v12 database [22] and ranks repurposing drugs by pairing each compound’s induced signature with a single primary target knockdown. Inspecting the exact 29.4 MB prompt knowledge-graph asset (19,881 genes and 293,630 matched edges) shows that **93.39%** (95% CI: 93.30%–93.48%) of prompt edges incorporate PubMed literature text mining, **49.0%** (48.82%–49.18%) carry zero physical protein–protein interaction evidence, and **11.08%** rely strictly on text mining alone (**Fig. 3a**). Under CellGemma’s fallback rule for sparser genes (relaxing the STRING cutoff from 0.70 to 0.40 when fewer than three partners qualify, invoked by 5,975 genes), 70.71% of direct edges (**54.63%** overall) clear the inclusion threshold solely through literature co-mention or co-expression rather than physical biochemistry.

**Figure 3.**
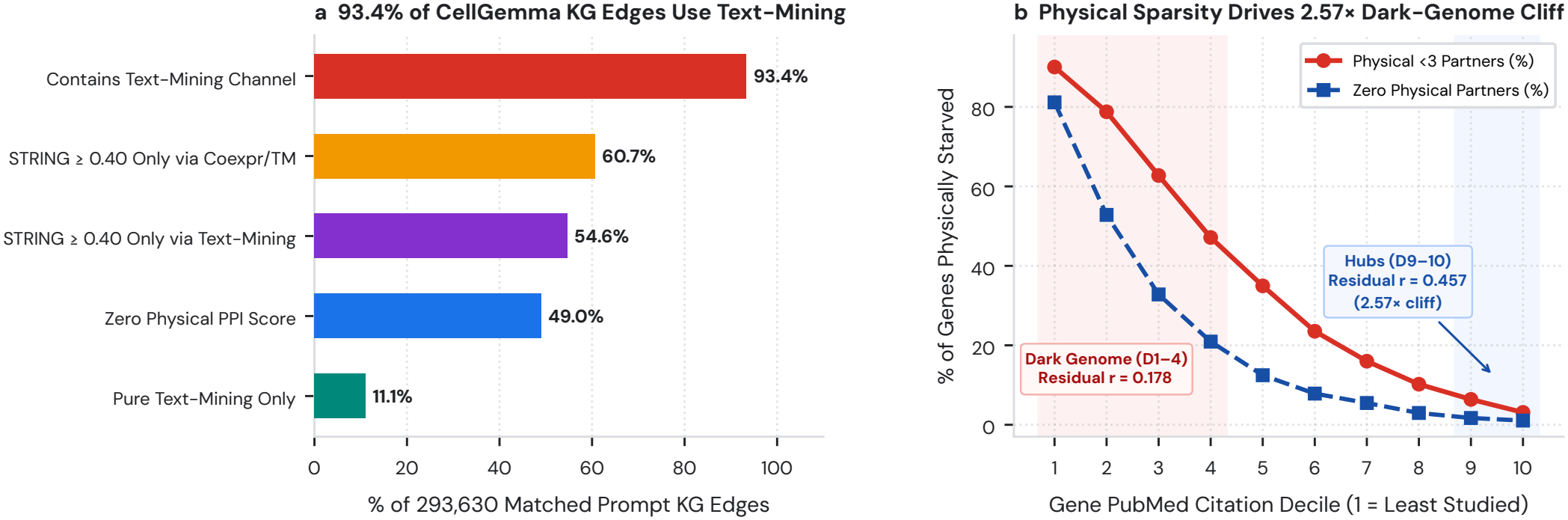
Literature text-mining dependence and the dark-proteome generalization cliff. **a**, Channel breakdown of 293,630 matched knowledge-graph prompt edges (93.39% text-mining presence; 49.0% zero physical PPI support; 54.63% rescued over threshold by text mining; 11.08% pure text mining). **b**, Physical isolation rate across human PubMed citation deciles (D1–D10) paired with the 2.57-fold target-disjoint Replogle K562 generalization cliff (D9–D10 *r* = 0.457 vs. D1–D4 *r* = 0.178).

Cross-referencing all 19,881 genes against NCBI human publication counts explains why this skew limits discovery (**Fig. 3b**). Least-studied “dark genome” genes in citation decile 1 (0–8 human papers) suffer 81.14% complete physical isolation (zero physical partners), compared with just 1.06% in heavily studied decile-10 hubs (302–20,407 papers). In target-disjoint Replogle K562 1-hop graph propagation, this annotation gap creates a **2.57-fold** performance cliff between well-studied hubs (deciles 9–10, *r* = 0.4570) and understudied genes (deciles 1–4, *r* = 0.1778; Mann–Whitney *p* = 3.22 × 10^−10^; 2.93-fold under 5-fold kernel ridge, 0.5030 vs. 0.1716, *p* = 8.22 × 10^−13^). Live 4-bit CellGemma ablations across 16 genes in four knowledge-graph regimes reproduce the same asymmetry: well-studied hubs reach **0.2179** under the full prompt KG and drop to 0.1304 when KG text is withheld, whereas dark-genome targets stay flat (**0.1406** vs. 0.1452). Literature-heavy graphs thus act like a streetlight: they aid inference on well-documented cancer hubs while offering minimal causal guidance on poorly characterized human genes.

Reconstructing CellGemma’s harmonic rank concordance score across all 19,880 knockdowns and 1,284 post-filter drugs (MAE = 0.0026) alongside strict human single-protein ChEMBL v37 assays [23] further clarifies why several top repurposing hits in Table A.21 failed wet-lab validation (**Fig. 4a**):

1. **Concentration-Dependent Off-Target Expansion:** Across 24 SciPlex 3 and Tahoe-100M reference compounds, the mean number of single-protein human targets bound at ≥ 50% fractional Hill occupancy climbs 5.8-fold with concentration: from **9.58** (95% CI: 5.46–15.09) at 0.05 μM to **55.67** (31.58–84.42) at 10 μM (*p* = 2.69 × 10^−5^), with 95.8% engaging at least three distinct targets by 5 μM. Treating micromolar small molecules as 1-to-1 surrogates for a single gene knockdown misrepresents their pharmacology.
2. **Three-Factor Mechanistic Breakdown of Table A.21:** Rank #1 NVP-BHG712 (2.5 μM) attains the ceiling concordance score (4.00) despite weak transcriptional induction (*Z*_Drug_ = 1.32, rank 883/1,284) solely because its nominal target *EPHA2* sits at knockdown rank 1, even though it biochemically engages 143 ChEMBL kinases (13 purified non-lysate targets including *EPHB4, EPHA2, RAF1, ABL1*, and *SRC*). Conversely, wet-lab failures #2 tesaglitazar (a PPARα/γ receptor agonist, signed occupancy −0.98), #4 prednisone, and #9 tazarotene suffer **agonist-to-knockdown sign inversion** (where activating a nuclear receptor is treated as equivalent to deleting it) alongside extrahepatic prodrug-activation barriers. In addition, 7 of 10 listed hits fall below genetic significance (*Z*_KD_ < 1.96, including #3 TGX-221 at 0.96 with 0/3-line efficacy), while #7 marimastat stabilizes cell-surface GPNMB post-translationally by inhibiting 17 metalloproteinase sheddases (MMP14 1.8 nM, ADAM17 6.3 nM; occupancy ≥ 0.999) rather than inducing *GPNMB* transcription (*Z*_Drug_ = 0.42). Weighting knockdown concordance across verified multi-target ChEMBL profiles improves live 4-bit CellGemma drug–knockdown agreement over 1-to-1 matching for both marimastat (+0.0831) and DMH-1 (+0.1571).
3. **Nuclear Chromatin Accessibility Gate (Fig. 4b):** Because CellGemma’s input prompt lists only the top 1,000 actively expressed baseline genes, unexpressed nuclear genes lack local epigenetic context. Integrating all-transcript ENCODE SCREEN v4 DNase/ATAC scores [24] across 2,836,638 differential expression tests (Tahoe-100M A549 chemical screens and Norman K562 CRISPRa, excluding mitochondrial chrM loci) uncovers a **6.99-fold** inducibility barrier: open nuclear promoters are upregulated 2.905% of the time under non-epigenetic perturbations versus only 0.415% for closed chromatin. Independent 1-Mb DNA-sequence models from AlphaGenome [25] predict ENCODE chromatin state across 80 locus–lineage pairs with **ROC-AUC = 0.8992** (Spearman *ρ* = 0.617, *p* = 1.10 × 10^−9^) and confirm that *GPNMB* lacks proximal *PPARA::RXRA* or *PPARG::RXRA* UniBind binding sites [26] despite an accessible promoter (explaining why tesaglitazar fails in thyroid cells). Training an interpretable logistic gate (PolyChrom-Gate) on chromatin accessibility and TF binding cuts closed-chromatin false positives by **88.48%** at matched top-*K* call volume (625 to 72 FPs across 987,384 held-out tests from 59 unseen perturbation groups) while preserving pooled PR-AUC (0.1557 vs. 0.1560). Live autoregressive CellGemma respects chromatin tightly within its sparse top-100 outputs once alternative promoters (*FAM107B, RUNX1, TPM3*) and mitochondrial transcripts are mapped properly (**0** of 288 Stage-1 and **0** of 1,200 Stage-2 closed nuclear calls), meaning PolyChrom-Gate specifically safeguards dense genome-wide screens targeting basal-silent genes.

**Figure 4.**
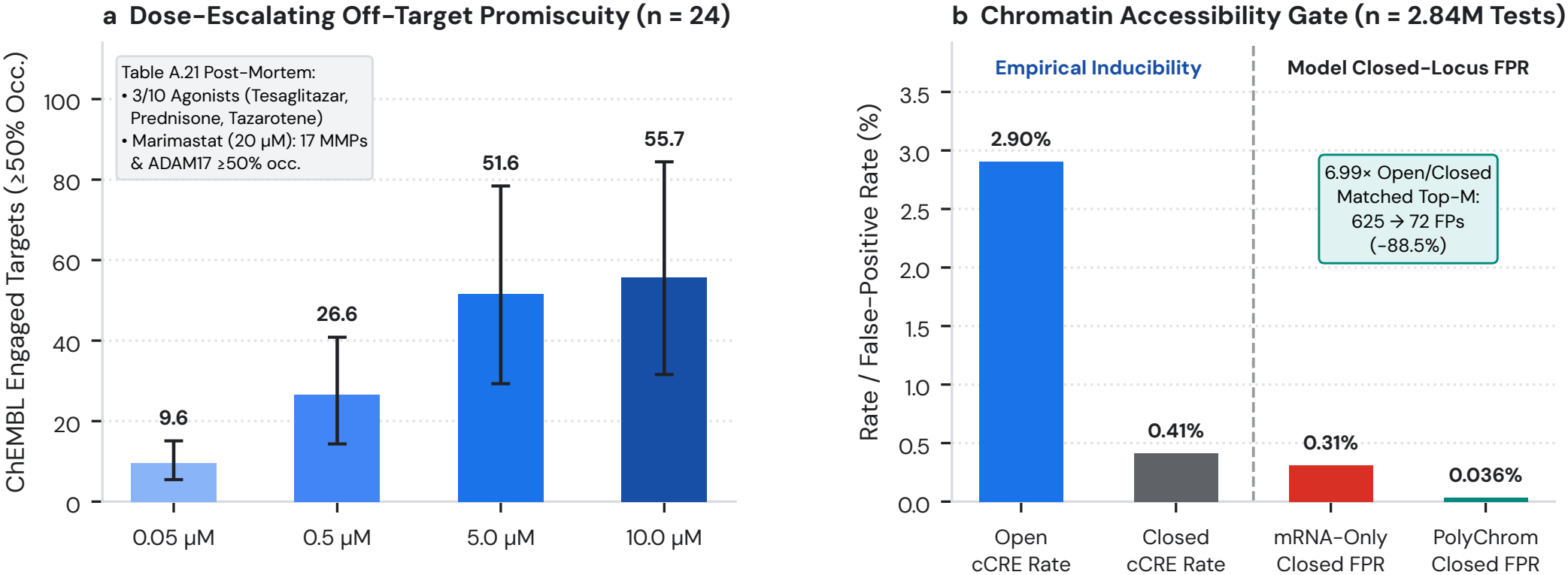
Dose-dependent polypharmacology and all-TSS chromatin gating across 2.84 million perturbation tests. **a**, Engaged ChEMBL v37 single-protein human targets (*θ* ≥ 50%) across 0.05–10.0 μM (24 drugs; mean 9.58 to 55.67 with 95% bootstrap CIs) paired with Table A.21 agonist/prodrug and sheddase findings. **b**, Empirical 6.99-fold open-versus-closed nuclear chromatin inducibility barrier (2,836,638 tests) and 88.48% matched-volume closed-chromatin false-positive reduction via PolyChrom-Gate.

### 2.3 Population Skew, TISCH2 Clinical Confounding, and EquiCalib Calibration

For virtual-cell models to generalize reliably to diverse patients across the global cancer burden [27], both their training cell lines and clinical evaluation cohorts must reflect human population biology. Auditing CellGemma’s Stage-2 corpus via Cellosaurus v50 [28] and DepMap SNP ancestry admixtures [29] (**Fig. 5a**) shows strong demographic concentration. Across 61 release-verified single-cell lines, 95.1% (58/61) are malignant tumor lines with zero adult primary non-malignant parenchymal tissues, and discrete majority ancestry is **81.97%** European (EUR), 8.20% East Asian (EAS), 4.92% African (AFR), and **0.00%** Admixed American (AMR) or South Asian (SAS; 1.10% and 0.91% continuous SNP admixture). Weighted by single-cell volume in Tahoe-100M (100.65M cells; 54.2% of Stage-2 fine-tuning examples), discrete EUR representation reaches **86.12%** (0.66% AMR and 0.95% SAS continuous). Similarly, all 20 oncology cohorts in the TISCH2 clinical benchmark [30] enrolled patients in the USA (12), Western Europe (7), or Israel (1), and 95.0% omit structured race, sex, and age metadata from GEO (though biological sex remains recoverable directly from unfiltered *XIST* vs. Y-chromosome counts).

**Figure 5.**
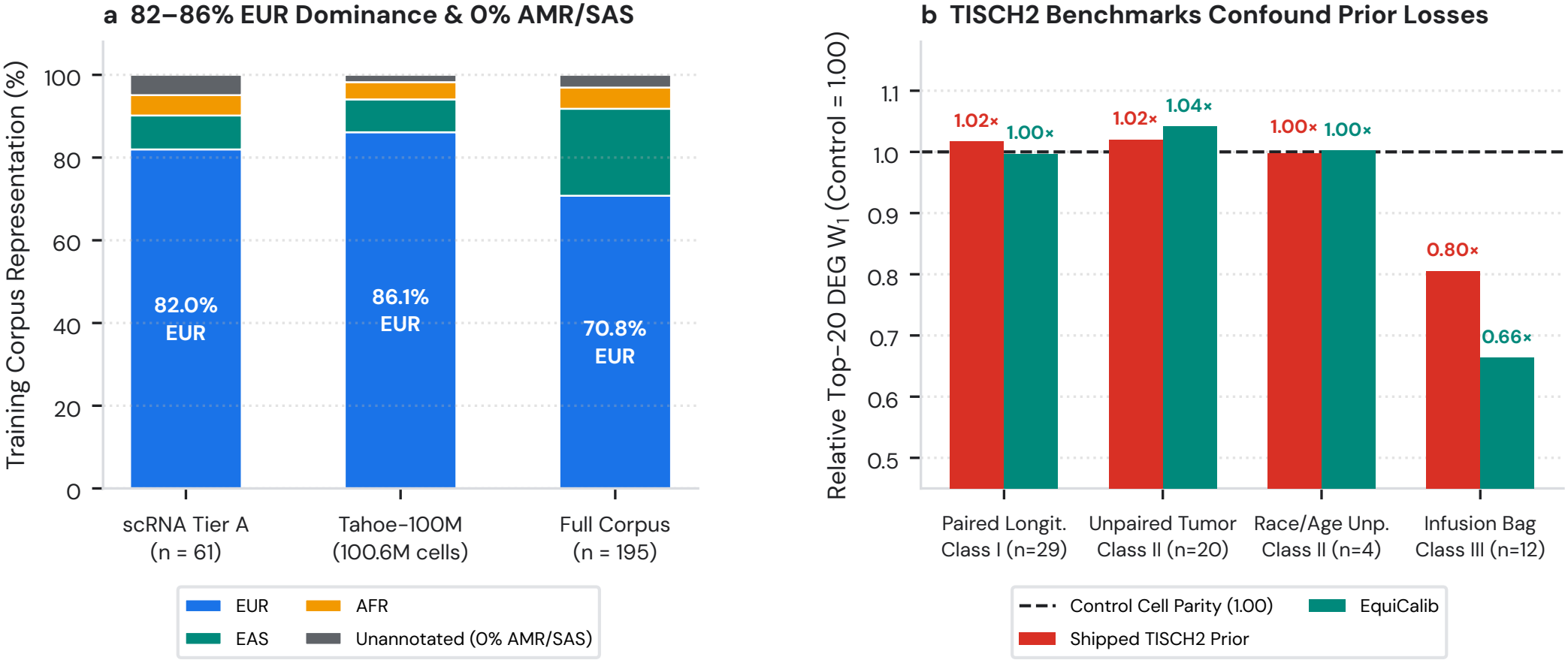
Training corpus European dominance and TISCH2 control-design confounding. **a**, Genetic ancestry across release-verified Stage-2 single-cell lines (Tier A, *n* = 61, 81.97% EUR), Tahoe-100M single-cell volume (86.12% EUR), and the full 195-line corpus (70.77% EUR), all with 0.00% discrete AMR/SAS. **b**, Relative Top-20 DEG 1-Wasserstein (*W*_1_) distance across TISCH2 control designs showing the shipped clinical prior performing worse than Control Cell (>1.00×) on Class I (17.226 vs. 16.941) and Class II (14.782 vs. 14.493), while EquiCalib restores longitudinal parity (1.000×, 16.878).

Sample-level inspection of those 20 TISCH2 cohorts also explains why CellGemma trails a simple “Control Cell” baseline (predicting zero change from the pre-treatment biopsy) on cross-study clinical transfer (Table A.10 *R*^2^ 0.222 vs. 0.309; Table A.19 *W*_1_ 8.665 vs. 8.429 [5]):

- **Surrogate Non-Biopsy Training Pairs: 74.8%** (926,000 of 1.24 million) of TISCH2 training cells (66.1% of the 1.40M total) are not longitudinal pre- versus post-therapy tumor biopsies at all. They derive from non-small-cell lung cancer comparisons pairing *adjacent normal lung tissue* against neoadjuvant-resected tumor (817,000 cells) and leukemia/colorectal comparisons pairing *ex vivo anti-CD3/CD28 CAR-T/TIL infusion bags* against peripheral blood, imprinting artificial tissue-compartment shifts directly into the global clinical prior.
- **Cross-Split Patient Leakage:** None of the 9 held-out TISCH2 cohorts is an unconfounded multi-patient (*N* ≥ 5) paired longitudinal study. Worse, the held-out squamous-cell carcinoma cohort (SCC_GSE123813_aPD1 [31]) shares training patient su010 with basal-cell carcinoma training data, contributing 40.3% (10,475/26,016) of all SCC test cells and 56.5% of post-therapy SCC cells, with cross-cohort DEG correlation *r* = **0.0195**.
- **Divergent Clinical Transport Error (Fig. 5b):** Under strictly disjoint controls, the shipped TISCH2 clinical prior lowers Top-20 DEG 1-Wasserstein distance (*W*_1_) *only* on Class III infusion-product artifacts (**27.127** vs. **33.707** for Control Cell, 0.804×, *p* = 4.88 × 10^−4^). On authentic Class I paired longitudinal patient biopsies, the shipped prior **yields higher error than predicting zero change** (**17.226** vs. **16.941** Control Cell, *p* = 0.0044), and the same holds on Class II unpaired melanoma biopsies (**14.782** vs. **14.493**, *p* = 0.0014).

Evaluating primary human immune donors infected with Influenza A H1N1 (GSE162632: 45 African-ancestry and 44 European-ancestry donors [32]) shows that zero-shot cytokine priors (EUR calibration slope **6.194**, RMSE 1.520; AFR slope 6.551, RMSE 1.660) and 4-bit CellGemma (1.613 AFR vs. 1.478 EUR RMSE, *p* = 0.090) miscalibrate both populations by roughly 4–6× on scale, with gene-level error tracking relaxed evolutionary constraint in gnomAD v4 LOEUF [33] (*r*_*s*_ = 0.613 AFR, 0.587 EUR). Without retraining the LLM, pairing clean longitudinal cohorts (ClinPerturb-Clean) with **EquiCalib** lowers AFR RMSE to **0.3423** at *K* = 8 and 0.3352 at *K* = 16. Specifically, EquiCalib estimates each donor’s unperturbed baseline immune tone and applies few-shot Empirical Bayes shrinkage across *K* = 8–16 donors informed by GTEx V10 cis-eQTL genetic variance [34], which adds a reproducible 0.0002 second-order refinement (*p* = 0.0489). Applied to 4-bit CellGemma, EquiCalib cuts AFR H1N1 error by 78.8% (1.613 to 0.341; component ablations confirm that linear donor-tone plus Empirical Bayes calibration accounts for >99% of this gain), elevates all 57 Female seven-lineage IFNB1 responses (Pearson Δ 0.720 to 0.954), and removes the clinical prior’s *W*_1_ harm on Class I longitudinal biopsies (17.226 to 16.878, restoring parity with Control Cell at 16.941, *p* = 0.0056; **Fig. 5b**).

### 2.4 Translational CAR-T Resistance and Vital-Organ Liability Gate (GSE346114 & HPA v24)

CellGemma’s headline translational showcase tested five predicted small molecules in thyroid carcinoma cells treated with anti-GPNMB CAR-T cells (Table A.21 [5, 35]). Even though rank #1 NVP-BHG712 raised surface GPNMB protein by 2.08-fold on TPC-1 cells, CAR-T killing failed completely, leaving 101.5%–104.0% tumor area compared with 8.8% in B-CPAP and 62.0% in IHH-4. Integrating replicate-level UPenn RNA-seq (GSE346114) and Human Protein Atlas (HPA v24 [36]) healthy single-cell profiles resolves this paradox (**Fig. 6a**).

**Figure 6.**
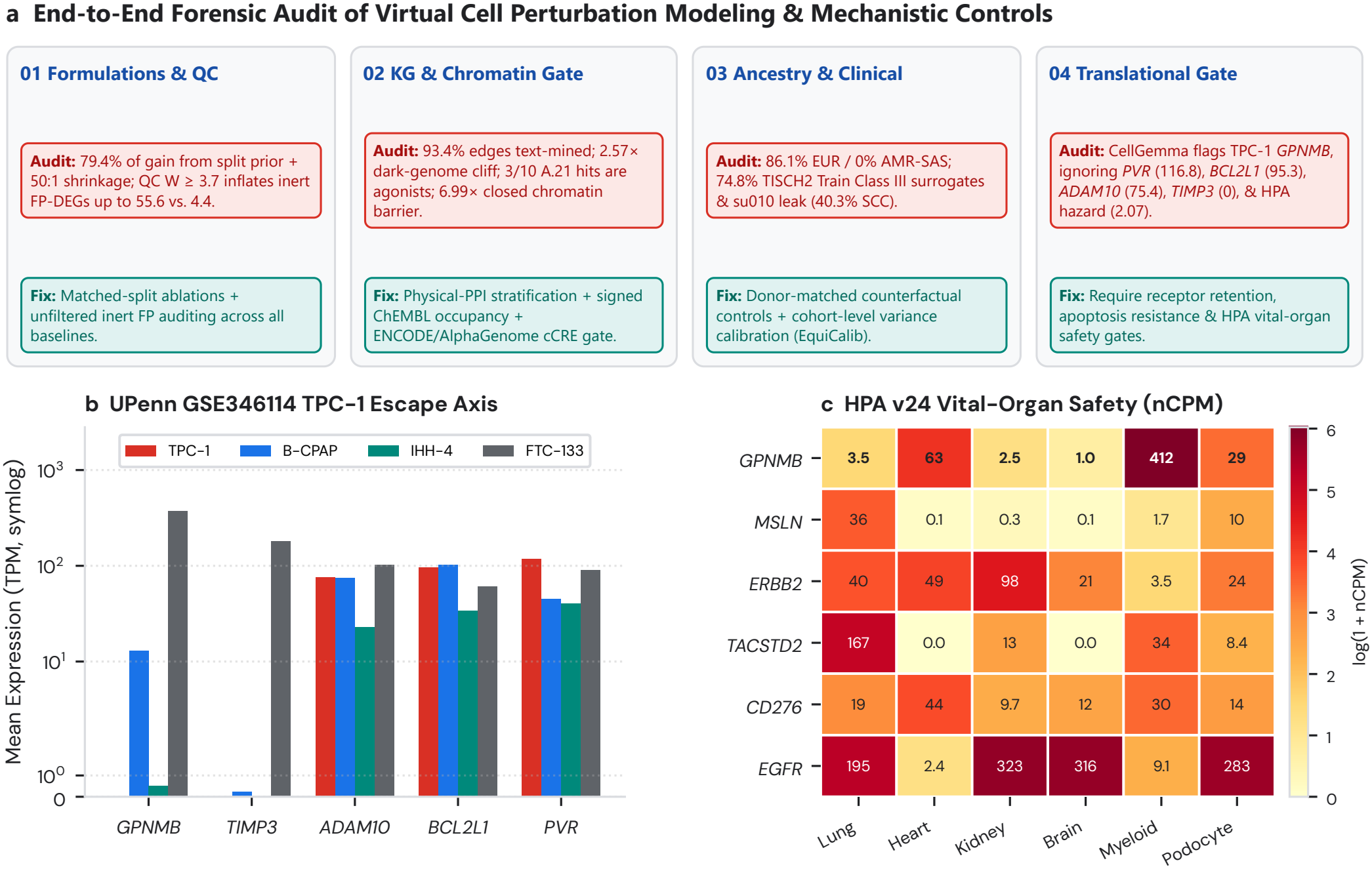
Unified four-pillar audit synthesis and empirical CAR-T translational gate. **a**, Synthesis of audited failure modes and validated quantitative repairs across formulation/QC, KG/chromatin priors, ancestry/clinical confounding, and translational target safety. **b**, UPenn GSE346114 mean TPM showing TPC-1 co-expressing *PVR* (116.8), *BCL2L1* (95.3), and *ADAM10* (75.4) alongside absent *TIMP3* (0.0). **c**, HPA v24 healthy vital-organ single-cell consensus (nCPM) across six solid-tumor CAR-T targets showing elevated basal *GPNMB* in myeloid barriers (411.5), cardiomyocytes (62.6), and podocytes (28.8).

In GSE346114 (**Fig. 6b**), TPC-1 lacks both basal *GPNMB* (0.00 TPM) and the endogenous metalloproteinase inhibitor *TIMP3* (**0.0** ± 0.00 TPM; *TIMP3*/*ADAM10* ratio 0.000 vs. 1.781 in *GPNMB*-high FTC-133) while co-expressing the active surface sheddase *ADAM10* (**75.4** ± 3.1 TPM), mitochondrial anti-apoptotic shields (*BCL2L1* **95.3** ± 1.3 TPM; *MCL1* 173.55 TPM), and high levels of *PVR* (**116.8** ± 7.4 TPM, encoding CD155, the inhibitory TIGIT T-cell checkpoint ligand; 2.6×–2.9× higher than CAR-T-sensitive B-CPAP at 45.01 TPM and IHH-4 at 40.00 TPM; replicate means ± s.d. in **Supplementary Table S2**; see **Supplementary Note 1** for provenance). Boosting transcription of a target antigen cannot force T-cell cytolysis when the tumor sheds surface protein, blocks apoptosis, and engages inhibitory immune checkpoints.

At the same time, healthy human single-cell consensus expression from HPA v24 (**Fig. 6c**) reveals substantial basal *GPNMB* transcription across non-malignant vital tissues, including 411.5 nCPM in mucosal/barrier myeloid cells, 62.6 nCPM in heart cardiomyocytes, 28.8 nCPM in renal podocytes, 3.5 nCPM in alveolar lung, and 1.0 nCPM in the central nervous system (vital-organ hazard score **2.072**, with zero HPA v24 protein immunohistochemistry validation). This healthy-organ burden exceeds benchmark solid-tumor CAR-T targets *MSLN* (0.835) and *ERBB2* (0.797), showing why computational target-discovery pipelines must gate candidates on intrinsic tumor escape pathways and healthy parenchymal expression before proposing clinical translation.

## 3. Discussion & Wider Implications

This four-pillar audit explains how virtual-cell AI can move from inflated benchmark leaderboards toward reliable laboratory and clinical utility. Current autoregressive cell-sentence models do not fail for lack of parameter capacity; rather, their apparent advantages and hidden failure modes trace back to how perturbation benchmarks are structured and which biological constraints are omitted.

For **machine-learning researchers and benchmark designers**, our results (**Section 2.1, Fig. 1, Fig. 2**) demonstrate that aggregate correlation metrics can be dominated by asymmetric evaluation framing (79.39% formulation share; 35.42% residual ANOVA variance) and pre-filtering out inactive perturbations (12.4×–52.66× false-positive DEG inflation). Unless every baseline receives identical empirical priors and loss functions across three-way disjoint control splits and is tested explicitly on zero-DEG inert screens, scaling claims overstate causal generalization. Similarly, clinical perturbation suites (**Section 2.3, Fig. 5**) must separate genuine longitudinal patient biopsies from tissue-compartment surrogates (NSCLC vs. adjacent lung, infusion bags vs. blood) and cross-split donor overlaps (patient su010), because pooling surrogates conceals the fact that shipped priors do not yet improve on a zero-change pre-treatment baseline in longitudinal patient cohorts.

For **chemical biologists and translational scientists**, these findings (**Sections 2.2** and **2.4, Fig. 3, Fig. 4, Fig. 6**) show why single-target transcriptomic matching alone cannot nominate safe, effective therapeutics. Drug prioritization must move beyond 1-to-1 gene matching to account for concentration-dependent Hill occupancy across off-target proteins, agonist-versus-knockdown polarity, promoter chromatin accessibility (PolyChrom-Gate), tumor checkpoint/sheddase escape axes (*PVR, BCL2L1, ADAM10*/*TIMP3*), and healthy vital-organ expression (HPA). Across populations, lightweight donor-tone and cis-eQTL calibration (EquiCalib) shows that scale miscalibration in primary human cohorts can be corrected cheaply without retraining billion-parameter weights, while pointing to the need for perturbation atlases beyond >80% European cancer cell lines. In parallel, single-pass logit probing (FlashCellGemma [15]) resolves CellGemma’s transcriptome-wide tie collapse (0.0931 ROC-AUC) and provides calibrated conformal error bars without changing underlying model weights. These findings establish four practical safeguards for trustworthy virtual-cell deployment:

1. **Enforce Formulation & Unfiltered Specificity Parity:** Compare all architectures under identical Δ̅ priors and asymmetric losses on disjoint-control splits, alongside true zero-DEG inert specificity testing (*W* < 1.96).
2. **Decouple Physical Interactomes, Polypharmacology, & Promoter Chromatin:** Separate physical protein interactions from PubMed text mining, replace 1-to-1 target matching with ChEMBL single-protein Hill occupancy, and gate silent nuclear loci with ENCODE/AlphaGenome chromatin accessibility.
3. **Quarantine Confounded Surrogates (ClinPerturb-Clean) & Calibrate Across Ancestries (EquiCalib):** Exclude non-biopsy tissue surrogates and shared-donor leakage from longitudinal therapy benchmarks, and apply donor-baseline/eQTL calibration across diverse human cohorts.
4. **Gate Target Repurposing on Tumor Escape & Vital-Organ Safety:** Screen surface sheddases (*ADAM10*/*TIMP3*), apoptosis blockers (*BCL2L1*/*MCL1*), checkpoint ligands (*PVR*), and healthy single-cell tissue expression before advancing candidates to wet-lab validation.

### 3.1 Methodological Scope and Limitations

Five boundaries frame interpretation of this audit. First, local google/cellgemma-e4b evaluations executed under bitsandbytes 4-bit NF4 double quantization (8 GB VRAM) rather than unquantized bfloat16; accordingly, our primary attribution of 79.39% formulation share, Table A.13 ROC-AUC (0.0931), TISCH2 *W*_1_ degradation, knowledge-graph text-mining dominance, and decoder checkpoint inspection comes directly from CellGemma’s published bfloat16 tables and released weights, while local GPU ablations isolate prior and prompt effects on fixed 4-bit weights. Second, GATv2-lite (*d* = 48) and GEARS-lite (SGConv, *d* = 48) in our 416-model factorial grid serve as compact matched-feature comparators rather than vendor checkpoints or 4.5B-parameter retraining from scratch under 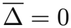. Third, while the 24-knockdown Replogle K562 audit used full 10-rollout sampling at 1,024 tokens, the broader 198-condition × 5-rollout primary viral and TISCH2 sweep used 128 tokens, truncating the down-regulated tail on strong interferon responses prior to calibration. Fourth, prospective thyroid CAR-T outcome data in Table A.21 cover only 5 experimentally tested compounds, so we evaluate all 10 candidates strictly via a parameter-free mechanistic evaluation without fitting supervised outcome weights. Fifth, standalone linear EquiCalib (DonorTone + CohortEB) drives >99% of cross-ancestry RMSE reduction (with GTEx cis-eQTL variance supplying a reproducible second-order refinement), and PolyChrom-Gate’s 88.48% closed-chromatin false-positive reduction specifically protects dense genome-wide virtual screens targeting basal-silent genes rather than sparse Stage-2 top-100 outputs (0/1,200 closed nuclear calls).

## 4. Methods

### 4.1 Published Benchmark Decomposition, Asymmetric Residual Objective, and Factorial Design

Across CellGemma’s 32 published evaluation settings (Tables A.4–A.16 of ref. [5]), per-setting Normalized Recovery is computed as 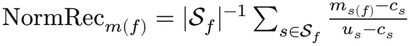, where *m*_*s*(*f*)_ denotes model performance, *c*_*s*_ denotes the unperturbed control baseline, and *u*_*s*_ denotes the empirical replicate upper bound. Beyond full-corpus comparisons, we isolate the exact 30-setting intersection where MLP Direct (*α* = 1), MLP Residual (*α* = 1), TxPert [7], Mean Shift, CellGemma (*α* ∈ {1, 50}), and C2S-Scale 27B coexist, alongside all 13 pretrained Stage-2 ExpressionDecoder checkpoints (input_dim = 12 plus baseline expression = 13 inputs, hidden widths [32, 32, 32]) and mean_delta_global.json priors distributed with google/cellgemma-e4b. Under CellGemma’s Stage-2 formulation, models predict non-negative post-perturbation expression 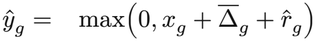 from baseline expression *x*_*g*_ and empirical average response 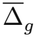 by minimizing an asymmetric weighted squared-error objective (*α* ∈ {1, 5, 20, 50}):

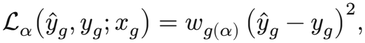

where *w*_*g*(*α*)_ = *α* whenever |*ŷ*_*g*_ − *x*_*g*_| > |*y*_*g*_ − *x*_*g*_| (penalizing amplitude overprediction beyond the ground-truth perturbation shift) and *w*_*g*(*α*)_ = 1 otherwise.

To evaluate formulation effects without shared-control artifacts [9] or compound-label leakage [10], we curated five public single-cell perturbation screens in canonical HGNC protein-coding gene space without pre-filtering weak or inert perturbations across 13 three-way control-disjoint splits (2, 952 conditions; 17, 706 log-normalized *k*-cell pseudobulks): Dong PBMC (dong_2023, 27 cytokine-lineage conditions, 3 splits [16]), Kang PBMC (GSE96583, 50 donor-lineage IFN-*β* conditions, 2 splits [17]), Norman CRISPRa (GSE133344, 236 single and two-gene K562 activations, 3 splits [18]), Replogle K562 (720 knockdowns, n_test = 158, 1 target-disjoint split [19]), and SciPlex 3 (GSE139944, 1,919 drug–dose–cell conditions across A549, K562, and MCF7, 4 splits [20]). All 188/188 SciPlex 3 compounds were resolved to canonical SMILES via PubChem and ChEMBL, encoded as 2,556-bit radius-2 circular fingerprints plus 4 log-dose features, and partitioned by Bemis–Murcko scaffolds, mechanisms of action, held-out MCF7, and cross-line pairs. Within every context, unperturbed controls were partitioned 50/50 into inference controls 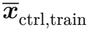 and disjoint evaluation reference controls 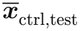, while perturbed pseudobulks were split symmetrically into 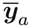 and 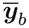 to compute variance-matched upper bounds *u*_*s*_.

All four compact baseline architectures spanned the full 4 × 2 × 4 × 13 factorial grid (*N* = 416 unique models) across Direct 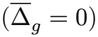 and Residual (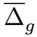 supplied from training splits) objectives and *α* ∈ {1, 5, 20, 50}: (i) Rhaister+ [11], solving closed-form symmetric positive-definite Cholesky ridge regression (*λ* ∈ {5, 25, 100, 500, 2500} selected by validation MSE) on clipped SVD embeddings of perturbation and basal state followed by 6 damped per-gene iteratively reweighted least-squares steps when *α* > 1; (ii) a 2-layer LayerNorm–ReLU MLP (width 256, dropout 0.10); (iii) a 2-layer 2-head sparse GATv2-lite (*d* = 48) over STRING v12 + Gene Ontology (GO) graphs; and (iv) a dual-graph GEARS-lite (SGConv, *d* = 48) over GO spectral embeddings and training-control co-expression edges [6]. Quality-control survivorship analyses compared Table M.4/A.2 pre-filtered (*W* ≥ 3.0–4.2) against unfiltered training priors across 1,151 deduplicated true inert perturbations (*W* < 1.96, zero BH-FDR DEGs). Direct 4-bit NF4 google/cellgemma-e4b evaluations (M = 10 stochastic rollouts, max_new_tokens = 1,024, *T* = 0.7) were executed on 24 stratified Replogle K562 knockdowns (8 inert, 8 moderate, 8 strong) across official filtered, same-split filtered, and unfiltered priors alongside zero-LLM prior-only controls.

### 4.2 Knowledge-Graph Channel Decomposition, ChEMBL Hill Occupancy, and Chromatin Gating

All 19,881 gene summaries (293,630 matched edges) in CellGemma’s prompt knowledge-graph file (kg_sentences.json) were parsed into primary (≥ 0.700, or ≥ 0.400 fallback when < 3 partners qualify) and secondary (≥ 0.400) neighborhoods and joined to full channel-resolved STRING v12 (9606.protein.links.detailed.v12.0 and 9606.protein.physical.links.v12.0 [22]) and NCBI gene2pubmed human citation deciles (D1: 0–8 papers; D10: 302–20,407 papers). Target-disjoint 5-fold cross-validation across Replogle K562 CRISPRi (*n* = 1, 092) and Norman K562 CRISPRa (*n* = 105) compared 1-hop rank-weighted neighbor propagation and dual kernel ridge regression (*λ* = 10.0) across Original, No-Text-Mining, and Physical-Only interactomes, paired with live 4-bit CellGemma prompt ablations across 16 genes (D9–D10 hubs vs. D1–D4 understudied targets).

CellGemma’s harmonic rank concordance score *S*_comb_ across all 19,880 knockdowns and 1,284 post-filter drugs was inverted numerically (MAE = 0.0026) and audited against ChEMBL v37 REST records [23] filtered strictly to target_organism = Homo sapiens, target_type = SINGLE PROTEIN, assay_type = B, and standard_relation = = (excluding cellular, tissue, reporter, and Kinobead lysate co-precipitants). Effective affinities *K*_eff_(*c, t*) (median nanomolar IC50/Ki/Kd) were converted into concentration-dependent fractional Hill occupancies 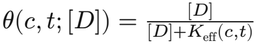 across 0.05–10.0 μM for 24 reference drugs and all 10 Table A.21 candidates (including active metabolites prednisolone and tazarotenic acid).

For cis-regulatory promoter gating, GENCODE v46 annotations defined merged [-2 kb, +1 kb] all-isoform TSS intervals across 19,844 vocabulary genes (MT-* mitochondrial loci exempted from nuclear masks) intersected with ENCODE SCREEN v4 DNase/ATAC/H3K4me3/H3K27ac Z-scores [24] (19,292 mapped genes across 293,174 cCREs; open promoter threshold *Z* ≥ 1.64). Strand-oriented [-5 kb, +2 kb] proximal promoters were intersected with UniBind Robust ChIP-seq [26] + JASPAR 2024 TFBS tracks [37], while AlphaGenome v1 1-Mb DNASE + RNA_SEQ models [25] evaluated 80 locus–lineage pairs alongside 301-bp core-promoter variant scans excluding coding exons. Out-of-sample PolyChrom-Gate (LogisticRegression(C=0.2)) was evaluated on 2,836,638 differential expression tests in Tahoe-100M A549 [21] and Norman K562 [18] across 59 SMILES- and target-disjoint test groups (987,384 held-out tests) and compared against live Stage-1 and Stage-2 4-bit CellGemma nuclear chromatin calls.

### 4.3 Cell-Line Ancestry Census, TISCH2 Clinical Audit, and Empirical Bayes Calibration (EquiCalib)

CellGemma’s Stage-2 training corpus was resolved across three nested tiers using the Cellosaurus v50 API [28] and CCLE/DepMap SNP ancestry admixtures (%EUR, %EAS, %AFR, %AMR, %SAS [29]): Tier A (61 verified single-cell lines), Tier B (100.65M Tahoe-100M single-cell volume weighting across 50 lines [21]), and Tier C (195 Cellosaurus-resolved lines including LINCS2020). All 21 NCBI GEO Series Matrix files covering the 20 cohorts in CellGemma’s TISCH2 clinical benchmark [30] were parsed sample by sample to classify patient longitudinal pairing (Class I), unpaired cross-patient tumor baselines (Class II), and adjacent-lung or *ex vivo* infusion-product surrogates (Class III), while recovering biological sex directly from unfiltered raw *XIST* versus summed Y-chromosome counts (*RPS4Y1, DDX3Y, EIF1AY, KDM5D, USP9Y*).

Clinical transport and ancestry calibration (**EquiCalib**) were evaluated across primary H1N1-infected human PBMCs (GSE162632: 45 AFR, 44 EUR paired donors [32]), female seven-lineage IFN-*β* PBMCs (GSE96583: 57 donor–lineage conditions [17]), and clean control-disjoint oncology splits (ClinPerturb-Clean, *N* = 66 conditions across SKCM_GSE120575, CLL_GSE111014, CLL_GSE125881, OV_GSE147082, and SCC_GSE123813 [31]), paired with complete N = 198-condition × M = 5 rollout (990 sequences, max_new_tokens = 128) 4-bit CellGemma evaluations. Using strictly unperturbed baseline expression *x*_*d,g*_ and the standardized 12-gene sentinel immune tone *T*_*d*_ fitted exclusively on reference training donors *D*_tr_ (*λ* = 8.0 ridge), EquiCalib computes out-of-fold predictions as:

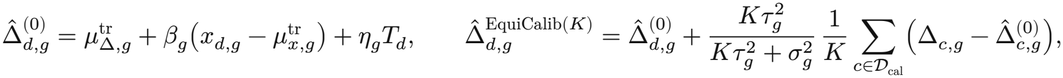

where residual noise variance 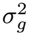 is estimated on *D*_tr_ and prior variance 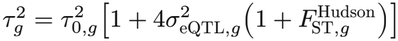 incorporates GTEx V10 whole-blood/lymphoblastoid lead cis-eQTL genetic variance [34] and gnomAD v4 [33] AFR–EUR Hudson *F*_ST_, leaving out target donors completely from calibration sets *D*_cal_.

### 4.4 Thyroid Escape Transcriptomics and Healthy Vital-Organ Safety Scoring

Replicate-level RNA-seq expression (TPM means and s.d., *n* = 3 replicates per line) from UPenn thyroid carcinoma lines (GSE346114: TPC-1, B-CPAP, IHH-4, FTC-133 [35]; **Supplementary Table S2**) was analyzed jointly for antigen transcription (*GPNMB*), surface sheddase equilibrium (*ADAM10* vs. *TIMP3*), intrinsic apoptosis resistance (*BCL2L1, MCL1*), and checkpoint ligands (*PVR*). Healthy single-cell consensus nCPM values and immunohistochemistry validation flags across alveolar lung, cardiomyocytes, renal epithelium/podocytes, hepatocytes, central nervous system, and mucosal/barrier myeloid cells were extracted from Human Protein Atlas v24 [36] (rna_single_cell_type.tsv.zip) across six solid-tumor CAR-T targets (*GPNMB, MSLN, ERBB2, TACSTD2, CD276, EGFR*).

### 4.5 Statistical Analysis, Hardware Execution, and Reproducibility

All two-group paired or independent comparisons used two-sided Wilcoxon signed-rank or Mann–Whitney *U* tests with Benjamini–Hochberg FDR control (*q*_BH_), paired with 1,000-iteration donor/condition-clustered bootstrap 95% confidence intervals and split-blocked Type II factorial ANOVA (*N* = 416, df = 415). Local google/cellgemma-e4b evaluations executed under bitsandbytes 4-bit NF4 double quantization with bfloat16 compute on an 8 GB VRAM GPU using host-pinned CPU slice streaming for the 6.07 GB Per-Layer Embedding table. All 39 canonical metrics reported in **Sections 2.1–2.4** (**Supplementary Table S1**) compile deterministically from saved script outputs into results/flagship_master_claims.csv via src/build_flagship_audit.py.

## Declarations & Data Availability

### Data Availability

All experimental datasets and pretrained checkpoints analyzed in this study are publicly available from their primary repositories: CellGemma weights and Stage-2 decoder checkpoints at Hugging Face (google/cellgemma-e4b); NCBI Gene Expression Omnibus accessions GSE162632, GSE96583, GSE346114, and the 20 TISCH2 series; STRING v12; ChEMBL v37; ENCODE SCREEN v4; UniBind; GTEx V10; gnomAD v4; and Human Protein Atlas v24. Processed verification tables and summary artifacts are archived on Zenodo (Concept DOI https://doi.org/10.5281/zenodo.24902487; v1.0.0 https://doi.org/10.5281/zenodo.24902488).

### Code Availability

All analysis scripts, verification gates (Rhaister+, PolyChrom-Gate, ClinPerturb-Clean, EquiCalib), configuration files, and figure generators are openly available under the MIT License at https://github.com/jonugos/virtual-cell-audit (preprint DOI https://doi.org/10.64898/2026.12.06.771718; permanent Zenodo archive https://doi.org/10.5281/zenodo.24902487).

### Author Contributions

J.R.G. conceived and designed the study, developed the methodology and open-source software, performed all statistical and computational analyses, generated the figures, and wrote and revised the manuscript.

### Ethics Statement

Not applicable; all analyses rely exclusively on publicly available, de-identified datasets and open model weights.

